# Mucin candidates detected in seawater surrounding *Exaiptasia diaphana* (Cnidaria: Anthozoa)

**DOI:** 10.64898/2026.12.04.771523

**Authors:** Josephine M. Oakley, John C. Bythell, J. Grant Burgess

**Affiliations:** School of Natural and Environmental Sciences (SNES), Newcastle University, Newcastle upon Tyne, United Kingdom; Centre for Bioinnovation, University of the Sunshine Coast (UniSC), Sippy Downs, Queensland, Australia

**Keywords:** *Exaiptasia diaphana*, secretome, mucin, seawater, proteomics, thermal stress, cnidarian mucus

## Abstract

Mucins contribute to the protective mucus layer and epithelial glycocalyx in vertebrates. We investigated whether mucin candidates could be recovered from seawater surrounding the sea anemone Exaiptasia diaphana without mechanically stimulating mucus release, and how their abundance varied during thermal stress and recovery. In a preliminary experiment, we sampled seawater surrounding one anemone at 5, 15, 30 and 60 min. Liquid chromatography-tandem mass spectrometry identified KXJ08715.1 at all four time points and KXJ09156.1 only at 60 min. Neither candidate was identified in seawater without an anemone. KXJ08715.1 has a predicted signal peptide, three von Willebrand factor type D domains and a C-terminal region rich in proline, threonine and serine. KXJ09156.1 has a predicted membrane anchor. In a separate experiment involving 75 anemones, we analysed 29 seawater protein profiles from control, heat-stress and cold-stress groups at two time points 17 h apart. KXJ08715.1 was represented in all 29 profiles. At the first collection, its estimated abundance in the heat-stress group (34°C) was 1.31 times that in the concurrent control (26°C). KXJ09156.1 was not identified in the thermal experiment. The recovery of KXJ08715.1 within 5 min and its higher abundance during heat stress support its use as a candidate for investigating mucosal responses to environmental change in cnidarians.

## Introduction

The surface of a sea anemone is in constant contact with seawater. Material released at this interface can reveal how the animal interacts with its surroundings. Coral mucus transports organic matter and traps particles on reefs (Wild et al., 2004), and high-molecular-weight carbohydrates released by corals can alter the composition of bacterioplankton communities (Thobor et al., 2024). Identifying individual proteins in the surrounding water offers a way to investigate the surface from which this material originates.

Proteomic studies have characterised mucus-associated proteins in sea anemones including *Anthopleura dowii*, *Bunodosoma caissarum* and *Actinia fragacea* (Ramírez-Carreto et al., 2019; Mazzi Esquinca et al., 2023; Barroso et al., 2025). In *A. dowii*, investigators collected mucus by rubbing the animal’s surface. In *B. caissarum*, they combined hypertonic exposure with mechanical stimulation near the oral disc. These approaches reveal the composition of harvested mucus. Sampling the surrounding water instead allows us to ask which proteins are recoverable without deliberately stimulating mucus release.

Mucins are of particular interest because they contribute to two complementary barriers in mammals. Gel-forming mucins such as MUC2 and MUC5B form the structural framework of mucus, while membrane-tethered mucins, including MUC1, MUC4 and MUC16, contribute to the epithelial glycocalyx (Lang et al., 2007; Argüeso et al., 2009; Button et al., 2012). Whether cnidarians use comparable proteins to maintain and protect their surfaces remains an open question (Oakley et al., 2026).

In *Actinia tenebrosa*, transcriptomic analyses have identified diverse mucin-like proteins, some with features of membrane-associated mucins (Haridi, 2022). The *Exaiptasia* genome provides a reference for relating seawater protein identifications to predicted structures (Baumgarten et al., 2015). An annotation such as “mucin-5B” alone cannot establish orthology, glycosylation or function.

We first asked whether mucin candidates could be recovered from seawater surrounding *Exaiptasia diaphana* without deliberately stimulating mucus release. We then examined their abundance during thermal stress and recovery in a separate experiment. Finally, we compared their predicted structures with those of secreted and membrane-associated proteins to explore their potential roles at the animal-water interface.

## Materials and Methods

### Preliminary seawater sampling experiment

In October 2019, we conducted a preliminary experiment to determine whether proteins released by *Exaiptasia diaphana* could be detected in the surrounding seawater without mechanical stimulation of mucus release.

A single anemone (*n* = 1) was obtained from the CC7 culture maintained at Newcastle University and placed in a Falcon tube containing seawater. Surrounding seawater was collected at 5, 15, 30 and 60 min. A separate seawater sample containing no anemone served as a negative control. Following the final seawater collection, the anemone was retained for protein analysis.

### Thermal stress and recovery experiment

In February 2020, a subsequent experiment investigated changes in the extracellular protein composition of *E. diaphana* during thermal stress and recovery. Anemones were obtained from the CC7 culture maintained at Newcastle University and placed individually in Falcon tubes containing seawater.

Anemones (*n* = 75) were allocated to three experimental groups comprising control (*n* = 30), heat stress (*n* = 25) and cold stress (*n* = 20). All groups were initially maintained at 26°C. The control group remained at 26°C throughout the experiment.

On 4 February 2020, the temperature of the heat-stress treatment was progressively increased from 26°C to 35°C. Cold stress was initiated at 10:45 by adding ice to the surrounding water bath until the temperature stabilised at 4°C.

Following sampling at 17:00 on 4 February, the cold-stress treatment was gradually returned to 26°C. Following sampling at 01:00 on 5 February, the heat-stress treatment was also returned towards 26°C. Subsequent samples were collected during recovery (Table 1).

**Table 1.** Complete sampling schedule, treatment temperatures, sample identifiers and numbers of *Exaiptasia diaphana* sampled during thermal stress and recovery in February 2020.

| **Date and time** | **Control** | **Heat stress** | **Cold stress** | **Total (n)** |
|---|---|---|---|---|
| 4 Feb, 08:00 | C1 - 26°C (5) | - | - | 5 |
| 4 Feb, 13:45 | C2 - 26°C (5) | HS1 - 30°C (5) | - | 10 |
| **4 Feb, 17:00** | **C3 - 26°C (5)** | **HS2 - 34°C (5)** | **CS1 - 4°C (5)** | **15** |
| 5 Feb, 01:00 | C4 - 26°C (5) | HS3 - 35°C (5) | CS2 - 26°C (5) | 15 |
| **5 Feb, 10:00** | **C5 - 26°C (5)** | **HS4 - 26°C (5)** | **CS3 - 26°C (5)** | **15** |
| 7 Feb, 08:30 | C6 - 26°C (5) | HS5 - 26°C (5) | CS4 - 26°C (5) | 15 |
| **Total** | **30** | **25** | **20** | **75** |

C, control. HS, heat stress. CS, cold stress. Numerical suffixes indicate successive sampling points within each treatment. Numbers in parentheses indicate the number of anemones sampled. Bold entries indicate collection points represented in the proteomic analysis.

At designated sampling intervals, surrounding seawater was collected and replaced with temperature-matched seawater. Separate anemones were used for terminal sampling at each time point. At terminal collection, each anemone was removed from its Falcon tube and frozen for subsequent protein analysis. The remaining seawater was retained separately.

A total of 75 anemones were sampled across six collection time points, yielding 150 terminal samples comprising 75 seawater samples and 75 corresponding animal-body samples. Additional seawater samples were collected at intermediate sampling intervals.

### Seawater sample selection for proteomic analysis

The present study focused exclusively on proteins recovered from the surrounding seawater. For the thermal stress and recovery experiment, samples from two collection points separated by 17 h were included in the proteomic analysis. The first collection, at 17:00 on 4 February, represented thermal stress, while the second, at 10:00 on 5 February, represented recovery. Control samples were collected concurrently at both time points. A total of 29 seawater protein profiles were available across six experimental groups (Table 2).

**Table 2.** Distribution of seawater samples included in the proteomic analysis of thermal stress and recovery.

| **Treatment** | **4 February, 17:00** | **5 February, 10:00** | **Total (n)** |
|---|---|---|---|
| Control | C3 - 26°C (5) | C5 - 26°C (5) | 10 |
| Heat stress | HS2 - 34°C (5) | HS4 - 26°C (5) | 10 |
| Cold stress | CS1 - 4°C (4) | CS3 - 26°C (5) | 9 |
| **Total** | **14** | **15** | **29** |

Numbers in parentheses indicate the number of seawater protein profiles available for analysis. Sample identifiers correspond to those presented in Table 1.

### Protein preparation and LC-MS/MS analysis

Protein preparation followed the ProtiFi S-Trap™ micro spin-column digestion protocol (version 4.7). Proteins were solubilised in sodium dodecyl sulphate (SDS) and triethylammonium bicarbonate (TEAB), reduced with tris(2-carboxyethyl)phosphine (TCEP) and alkylated with methyl methanethiosulfonate (MMTS). Samples were acidified with phosphoric acid before the addition of methanolic binding buffer. Proteins were retained on S-Trap micro spin columns, washed and subjected to enzymatic digestion. The resulting peptides were sequentially eluted, pooled, dried and reconstituted for mass spectrometric analysis.

Liquid chromatography-tandem mass spectrometry (LC-MS/MS) was performed by Newcastle University’s Protein and Proteome Analysis facility (NUPPA) using a SCIEX TripleTOF 6600 mass spectrometer. Processed protein-identification tables were supplied by NUPPA for subsequent analysis.

## Data analysis

### Identification of mucin candidates in the preliminary experiment

We screened the four preliminary seawater lists for host protein accessions bearing the prefix KXJ and the term “mucin” in their annotations. We retained candidates with an Unused score ≥2.0 and a Peptides(95%) count ≥1 in at least one timed collection. We compared each candidate with the negative control and the whole-animal preparation. Candidate selection was based exclusively on the seawater samples.

The four collections describe a time series from one individual. We used Peptides(95%) counts to describe identification evidence rather than protein abundance. The screening thresholds are distinct from an estimate of the false discovery rate (Elias and Gygi, 2007). Here, “secretome” refers to the proteins recovered from surrounding seawater, regardless of their route of release.

### Analysis of thermal-stress and recovery profiles

We matched the candidate accessions from the preliminary experiment to the 29 seawater profiles in the thermal experiment. We calculated the mean and sample standard deviation (SD) of the processed intensities for each treatment at each collection. We calculated the heat-to-control fold change at 17:00 by taking the base-2 antilogarithm of the difference between the HS2 and C3 means.

We report the six-group analysis of variance (ANOVA) and pairwise comparisons in the processed dataset. The ANOVA q-value describes variation across all six groups. We compared the heat and cold treatments with their concurrent controls at each sampling point. Each collection comprised a different set of animals.

### Reference-sequence analysis

We examined the amino acid sequences and Region annotations of GenBank records KXJ08715.1 and KXJ09156.1. We used archived Phobius predictions (Käll et al., 2004) to identify N-terminal signal peptides and membrane-spanning helices. Domain positions refer to the deposited protein models. Vertebrate mucin and SUSD2 schematics show selected features described by Moniaux et al. (1999) and Lang et al. (2007).

For each sequence, we calculated the proportion of proline, threonine and serine (PTS) residues in the full protein, the final 300 residues and each complete 100-residue window, advancing by one residue at a time. Coordinates are one-based and inclusive. These calculations describe sequence composition rather than glycan occupancy.

ChatGPT/Codex (OpenAI; accessed November-December 2026 at https://chatgpt.com) assisted with code preparation for tabulation, descriptive statistics and sequence-composition summaries. Source materials comprised the author-supplied processed NUPPA protein tables, sample identifiers and publicly available reference sequences and annotations. GPT-6.2 was used during the final revision on 13 December 2026; model identifiers for earlier sessions were not recorded. Calculation scripts and an AI-use record are provided in Supplementary Data S1.

## Results

### Mucin candidates in the preliminary seawater experiment

In the preliminary experiment, we identified KXJ08715.1, annotated as mucin-5B, at 5, 15, 30 and 60 min (Table 3). The whole-animal preparation also contained this candidate. Neither candidate appeared in the seawater control, which contained 58 other forward KXJ accessions. KXJ09156.1 met the identification threshold only at 60 min, with an Unused score of 2.00, one reported peptide and 0.93% sequence coverage at the 95% confidence setting. We did not identify KXJ09156.1 in the whole-animal preparation.

**Table 3.**
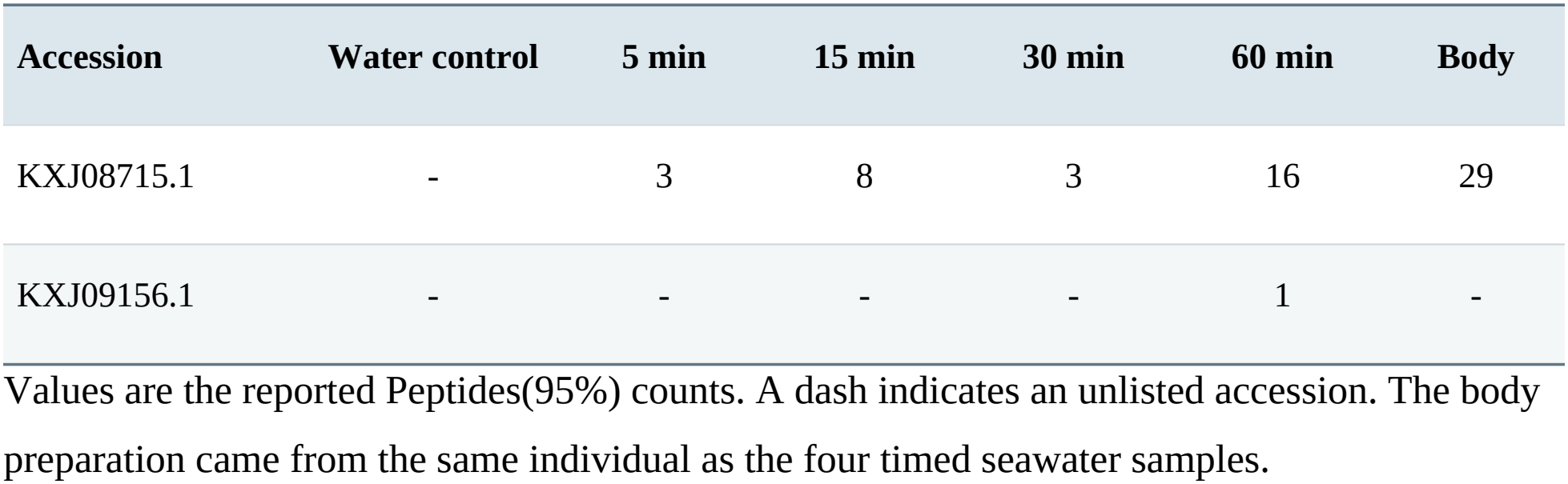
Peptide counts for the two candidates identified in the preliminary seawater series.

| **Accession** | **Water control** | **5 min** | **15 min** | **30 min** | **60 min** | **Body** |
|---|---|---|---|---|---|---|
| KXJ08715.1 | - | 3 | 8 | 3 | 16 | 29 |
| KXJ09156.1 | - | - | - | - | 1 | - |

Values are the reported Peptides(95%) counts. A dash indicates an unlisted accession. The body preparation came from the same individual as the four timed seawater samples.

### Candidate profiles during thermal stress and recovery

The thermal experiment yielded 14 seawater profiles during stress and 15 during recovery. KXJ08715.1 was represented in all 29 profiles. Its mean intensity (Table 4) was highest in the heat-stress group at 17:00 on 4 February (HS2, 34°C), with a 1.31-fold difference relative to the concurrent control (C3, 26°C). KXJ09156.1 was not identified in the thermal experiment.

**Table 4.** KXJ08715.1 intensity in seawater profiles during thermal stress and recovery.

| **Treatment** | **Stress (4 Feb, 17:00)** | **Recovery (5 Feb, 10:00)** |
|---|---|---|
| Control | C3 0.859 ± 0.181 | C5 0.851 ± 0.080 |
| Heat stress | HS2 1.249 ± 0.171 | HS4 1.119 ± 0.134 |
| Cold stress | CS1 1.047 ± 0.070 | CS3 0.826 ± 0.212 |

Values are means ± SD on the processed intensity scale supplied by NUPPA. Each group comprised five profiles except CS1 (four). Values are not absolute protein concentrations.

KXJ08715.1 intensity differed across the six groups (ANOVA, *q* = 0.00387). Pairwise comparisons identified higher intensities in HS2 than in the concurrent control (C3), the recovery control (C5) and the cold-recovery group (CS3). Neither treatment differed significantly from its concurrent control during recovery. The cold-stress group did not differ significantly from its control at 17:00.

### Sequence features of the two seawater candidates

The 2,162-residue KXJ08715.1 model contains three von Willebrand factor type D (VWD) domains at residues 534-688, 899-1057 and 1377-1548. A C8 domain follows each VWD, and three TIL regions lie among the repeats. Phobius predicts signal peptide cleavage after residue 30 and no subsequent membrane-spanning helix. Beyond the last C8 domain, the sequence becomes rich in serine and threonine. PTS content rises from 30.5% across the full protein to 75.3% in the final 300 residues. The most enriched 100-residue windows contain 90 PTS residues. The combined domain and composition profile is shown in Figure 1.

**Fig. 1.**
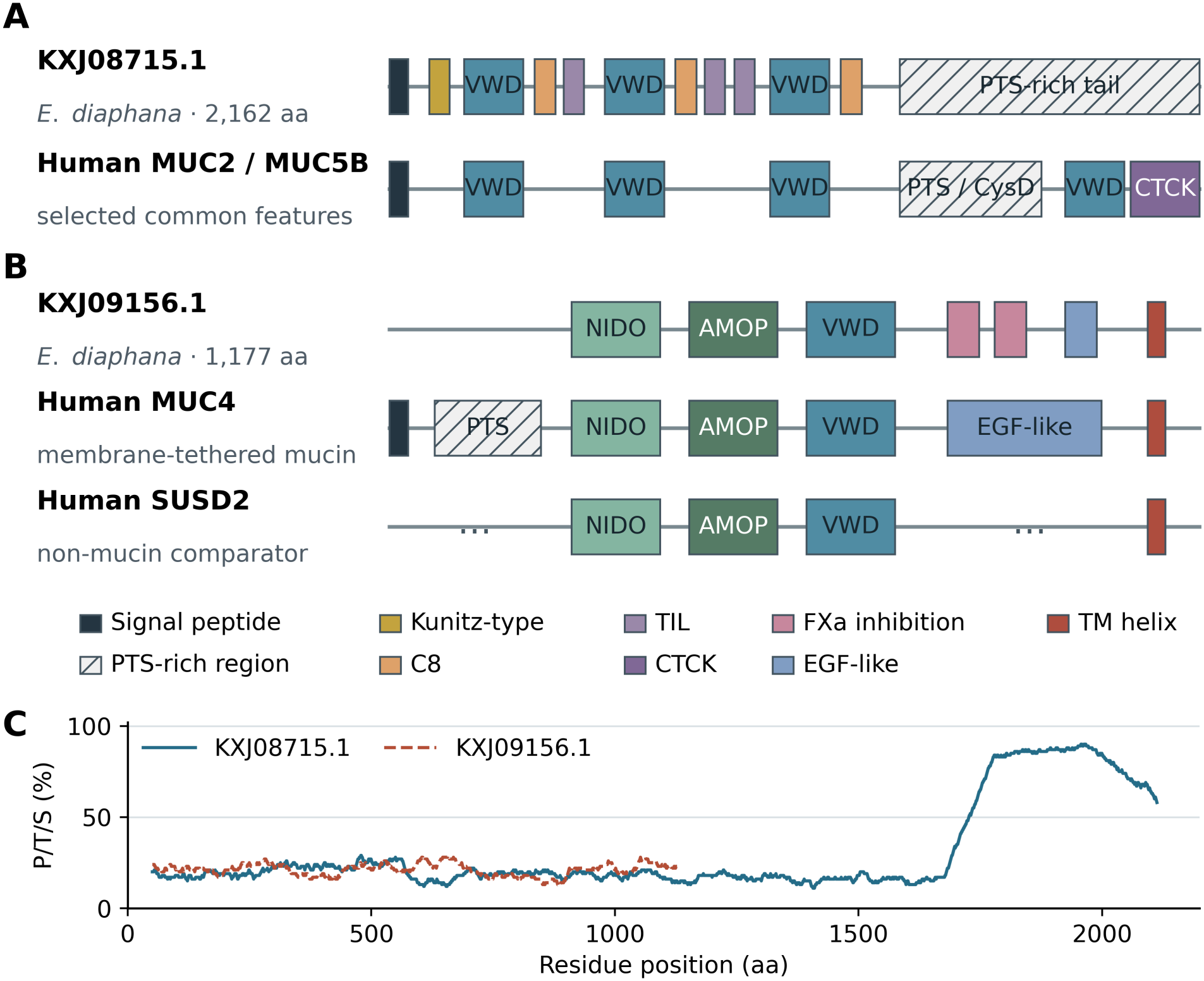
Domain features and PTS composition of seawater candidates. (A) KXJ08715.1 and selected human MUC2/MUC5B features. (B) KXJ09156.1, human MUC4 and SUSD2. Domains follow GenBank annotations; signal peptides and TM helices follow archived Phobius predictions. Vertebrate schematics follow Moniaux et al. (1999) and Lang et al. (2007). Rows run N to C, are not to scale and omit other features. VWD boxes denote individual domains, not D assemblies; PTS/CysD and MUC4 EGF-like features are grouped. The highlighted terminal 300 residues contain 75.3% PTS. (C) PTS percentages at 100-residue window midpoints. PTS, proline/threonine/serine; CTCK, C-terminal cystine-knot; TM, transmembrane. Shared domains do not establish orthology; profiles do not measure glycosylation or peptide coverage. Drawn using Matplotlib 3.10.8.

The 1,177-residue KXJ09156.1 model contains NIDO (29-180), AMOP (225-352) and VWD (367-529) domains. Two regions annotated as FXa_inhibition and a calcium-binding EGF-like region precede a predicted membrane-spanning helix at residues 1117-1139. Phobius predicts no cleavable N-terminal signal peptide in this model. PTS residues account for 21.2% of the full protein and 21.3% of its final 300 residues. Even its most enriched 100-residue windows contain only 29 PTS residues.

## Discussion

### What the two experiments establish

KXJ08715.1 was detectable in seawater within 5 min, without squeezing or scraping the anemone. Its identification at each subsequent collection and its representation in all 29 profiles from the thermal experiment extend this finding across animals and thermal conditions. By contrast, we identified KXJ09156.1 only in the 60 min sample from the preliminary experiment. The distinction between seawater and mechanically harvested mucus matters here. Seawater incubations have revealed how coral exudates influence microbial communities (Thobor et al., 2024), while direct mucus collection has identified proteins associated with the surface of several sea anemones (Ramírez-Carreto et al., 2019; Mazzi Esquinca et al., 2023; Barroso et al., 2025). Recovering a candidate from the surrounding water links these approaches, but the water alone cannot establish which tissue produced the protein or how it entered the sample.

### Interpreting the thermal comparison

At 17:00 on 4 February, the relative abundance of KXJ08715.1 was 31% higher in seawater from the heat-stress treatment than in the concurrent control. At 10:00 the following morning, both groups were at 26°C. The mean remained higher in the previously heated group, but the difference was not statistically significant. Each collection used different animals. The contrasts therefore describe the sampled groups, not individual trajectories or effects independent of the treatment baths.

Rewarming of the cold treatment began after the 17:00 collection on 4 February, whereas cooling of the heat treatment began after the 01:00 collection on 5 February. The two groups therefore had different recovery intervals. Bieri et al. (2016) observed increased host-cell detachment and algal degradation after cold shock at 4°C in CC7 anemones. Both shed cells and mucus can contribute proteins to the surrounding seawater.

### Comparisons with vertebrate mucins

The predicted signal peptide, absence of a subsequent membrane anchor and PTS-rich region downstream of three VWD domains support a secretory role for KXJ08715.1 (Figure 1A). This arrangement shares features with vertebrate gel-forming mucins such as MUC2 and MUC5B (Lang et al., 2007). The marked enrichment of PTS residues in the last 300 amino acids is consistent with a region that could carry extensive O-glycosylation. Establishing whether this protein contributes to a mucus gel will require biochemical characterisation of its glycans and assembly properties.

KXJ09156.1 provides a different comparison. Its NIDO-AMOP-VWD arrangement and predicted C-terminal membrane anchor resemble features of vertebrate MUC4 (Figure 1B). The same domain arrangement also occurs in SUSD2-related proteins, which lack the extensive PTS domain characteristic of MUC4 (Lang et al., 2007). KXJ09156.1 has only modest PTS enrichment and no predicted cleavable N-terminal signal peptide in the deposited model. The comparison therefore identifies a possible membrane-associated architecture rather than establishing MUC4 identity. Its single 60-minute identification at the retention threshold also gives this candidate less experimental support than KXJ08715.1.

### A proposed protective role at the cnidarian surface

In vertebrates, membrane-tethered mucins project glycosylated extracellular domains from the apical epithelial surface into the glycocalyx. In human airways, MUC1 and MUC4 have been localised within the periciliary brush, a hydrated macromolecular layer that separates overlying mucus from the epithelial surface and restricts particle penetration (Button et al., 2012). At the ocular surface, interactions between MUC1, MUC16 and galectin-3 contribute to glycocalyx barrier function; disrupting these interactions or mucin O-glycosylation increases epithelial permeability to a diagnostic dye (Argüeso et al., 2009).

Cnidarian mucins may play complementary roles at the animal-water interface (Oakley et al., 2026). KXJ08715.1 could contribute to an overlying mucus layer. If KXJ09156.1 is glycosylated and expressed at the apical surface, it could contribute to a cell-associated barrier. Localising both proteins in the epidermis and comparing their distribution in tissue, mucus and seawater would directly test these proposals. Figure 2 illustrates these proposed locations at the anemone surface.

**Fig. 2.**
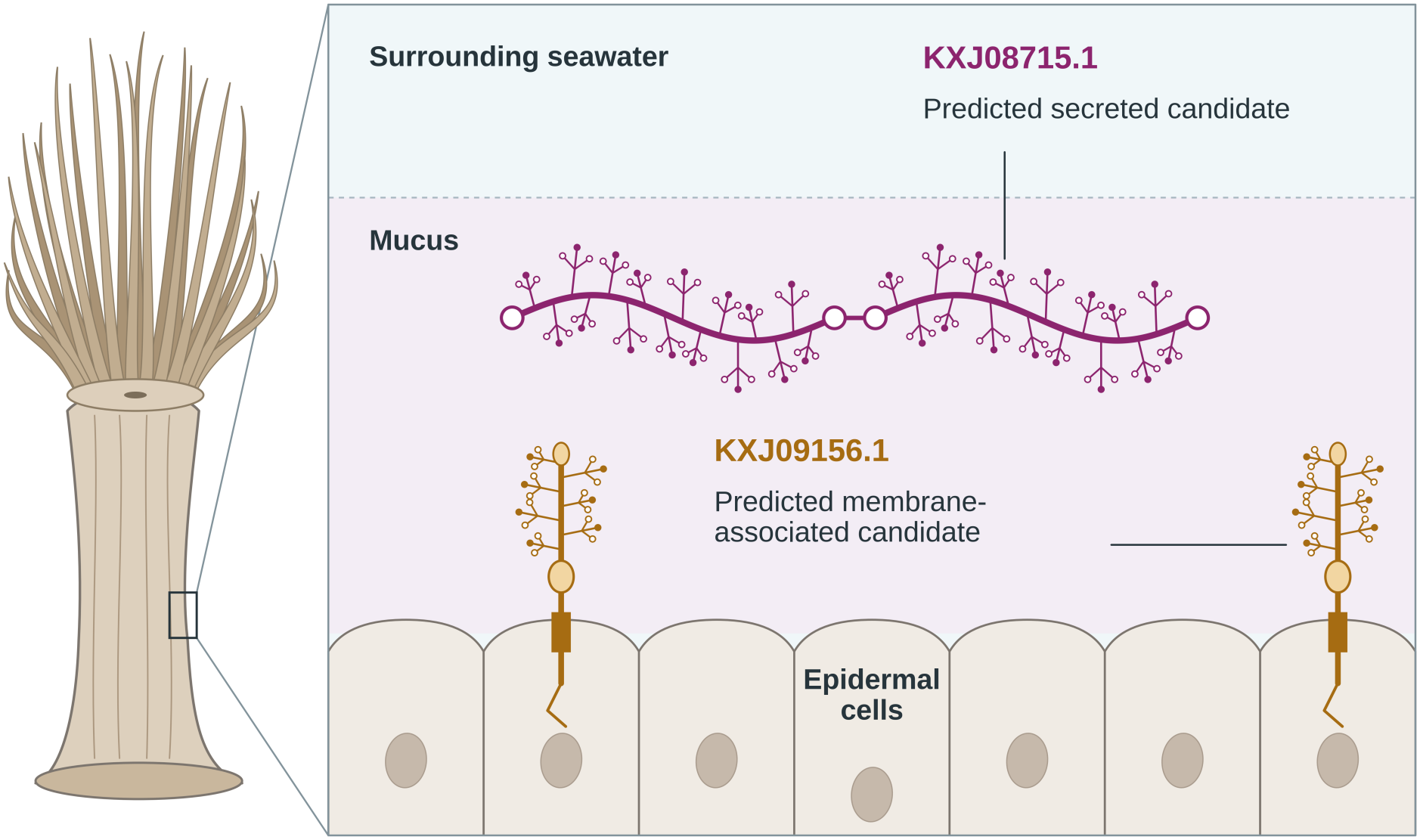
Proposed locations of seawater-detected mucin candidates at the *Exaiptasia diaphana* surface. KXJ08715.1 (magenta) is shown within mucus, consistent with its predicted signal peptide and absence of a predicted transmembrane domain. Two magenta molecules are joined to illustrate proposed polymerisation, without specifying a chemical linkage. KXJ09156.1 (amber) is shown at the apical membrane, reflecting its predicted C-terminal transmembrane segment. Localisation, glycosylation, polymerisation and protective roles remain hypothetical; seawater detection does not establish tissue origin or release mechanism. This original vector schematic is based on the author-described hypothesis and manuscript sequence features, not observed molecular structures, and is not to scale. Created using Matplotlib 3.10.8.

### Interpreting the 60-minute seawater identification

The single KXJ09156.1 identification at 60 min raises the possibility that membrane-associated material entered the seawater during collection. In cultured human ocular epithelia, tumour necrosis factor stimulated release of MUC1, MUC4 and MUC16, and induced MUC16 release altered epithelial barrier function (Blalock et al., 2008). This provides a precedent for investigating shedding in *E. diaphana*, but the pilot does not establish a time-dependent change. All four collections came from one animal. Normal surface turnover, handling or differences in analytical sensitivity could each explain the isolated observation.

We did not identify KXJ09156.1 in the whole-animal preparation. Suspension trapping captures proteins for digestion without selectively enriching mucins (ProtiFi LLC, n.d.; Zougman et al., 2014; HaileMariam et al., 2018). Recovery and protease accessibility influence mucin detection in complex mixtures (Mahoney et al., 2024). Mapping seawater-derived peptides relative to the predicted membrane anchor would help establish whether the extracellular portion of KXJ09156.1 enters the water.

### Implications for seawater-based monitoring

KXJ08715.1 is a practical candidate for follow-up because it appeared in the earliest pilot collection and had a higher mean signal in the heat treatment than in the concurrent control. The 5 min observation warrants testing short sampling intervals across multiple anemones. It does not establish a minimum collection time. Standardising water volume, collection duration and analytical recovery would allow comparisons between animals and experiments.

Thermal stress can alter coral mucus composition and antibacterial activity (Wright et al., 2019). If changes in a mucosal protein precede visible bleaching or loss of barrier function, a seawater measurement could help identify animals at risk. Testing this possibility will require repeated measurements in independently replicated treatments, alongside direct measures of barrier integrity and animal condition. A higher seawater signal could reflect protective secretion, damage to the surface, or both. A compromised mucus layer might increase susceptibility to disease, but the timing of such changes relative to disease onset remains unknown.

Figure 3 illustrates how adjacent seawater might eventually be collected around an anemone in its natural habitat. Before such an approach could be used to monitor cnidarians in the field, it would be necessary to distinguish the animal’s contribution from background proteins and to quantify the effects of dilution and water movement.

**Fig. 3.**
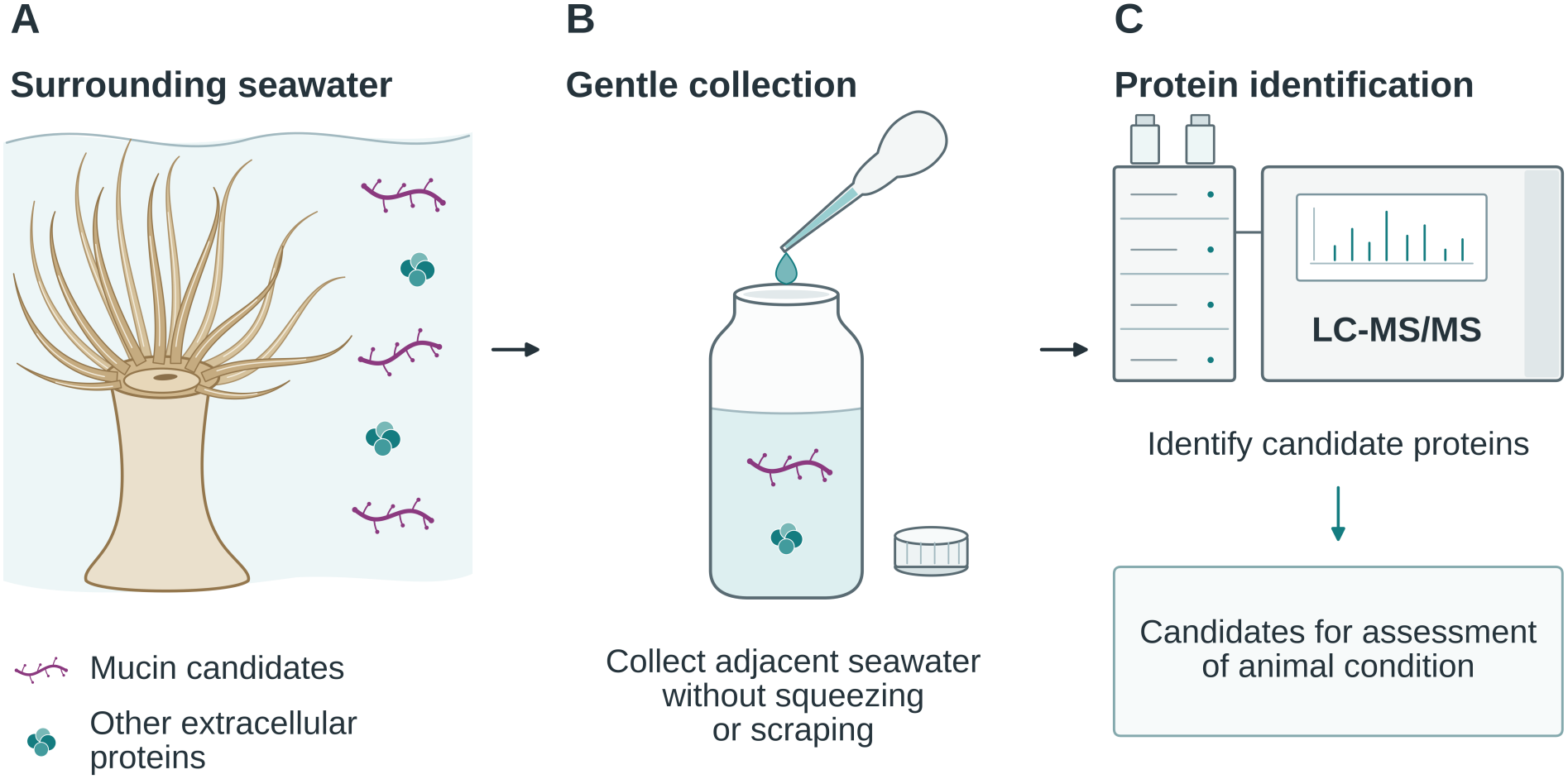
Proposed in situ sampling of the cnidarian secretome. (A) Mucin candidates and other extracellular proteins in seawater surrounding an anemone. (B) Collection of adjacent seawater without squeezing or scraping. (C) LC-MS/MS identification of proteins for subsequent assessment as candidate indicators of animal condition. The workflow depicts a proposed application; the present study used laboratory tubes and did not establish field diagnostic performance. Sampling nearby water avoids the deliberate stimulation used in some mucus proteomic studies (Ramírez-Carreto et al., 2019). Thermal stress can alter coral mucus composition (Wright et al., 2019). This original vector schematic is based on the author-described workflow; symbols do not represent molecular structures, sizes or relative abundances. Created using Matplotlib 3.10.8.

## Conclusion

We identified KXJ08715.1 in surrounding seawater at all four preliminary sampling times and across all six groups in the thermal experiment. Its relative abundance was 1.31 times that of the concurrent control during heat stress. Its predicted secretory architecture and consistent recovery from seawater make it a candidate for studying mucosal responses to temperature in *E. diaphana*. The single identification of KXJ09156.1 at 60 min provides a second lead for investigating the release of membrane-associated material. Linking these protein signals to barrier function is a necessary step towards minimally invasive monitoring of cnidarian health.

## Supporting information

Exaiptasia data

## Data availability

The processed protein-identification tables, thermal-stress intensity data, sample keys, reference sequences and reproducible summary calculations are provided in the supplementary data archive (Supplementary Data S1). Enquiries about the underlying instrument files should be directed to NUPPA.

## Acknowledgements

The authors thank the University of the Sunshine Coast for its support, Scott Cummins for his contributions to manuscript writing and editing, and the NUPPA facility and its staff for assistance with protein sample preparation and enzymatic digestion, LC-MS/MS analysis and provision of the processed protein data.

ChatGPT/Codex (OpenAI; accessed November-December 2026 at https://chatgpt.com, including GPT-6.2 for the final revision on 13 December 2026) assisted with manuscript drafting and editing, reference organisation and analytical code. Inputs included author-supplied manuscript drafts, processed NUPPA datasets and the cited public sequence information. The corresponding author confirms permission to provide the unpublished manuscript and NUPPA datasets to these tools. The authors retain responsibility for the accuracy, integrity and originality of the manuscript. Further details and available model metadata are provided in Supplementary Data S1.

## Author contributions

Josephine M. Oakley carried out the experimental work, analysed the data and prepared the manuscript. John C. Bythell supervised the MPhil research. J. Grant Burgess contributed to writing the manuscript.

