## Supplementary material for "Mucin candidates detected in seawater surrounding *Exaiptasia diaphana* (Cnidaria: Anthozoa)": Exaiptasia data: Figure_captions.txt

Figure 1. Domain features of the seawater candidates and vertebrate comparators. (A) KXJ08715.1 above selected shared features of human MUC2 and MUC5B. (B) KXJ09156.1 above human MUC4 and the non-mucin comparator SUSD2. Candidate domains derive from GenBank Region annotations; candidate signal peptide and transmembrane (TM) predictions derive from Phobius. Vertebrate schematics are literature-based (Moniaux et al., 1999; Lang et al., 2007). All rows run from N to C and are not to scale; other vertebrate features are omitted, not inferred absent. The VWD boxes denote individual domains, not complete D assemblies; the human PTS/CysD region and MUC4 EGF-like region are grouped. The KXJ08715.1 PTS highlight denotes its terminal 300 residues, with 75.3% PTS. Shared domains do not establish orthology. (C) PTS percentage at the midpoint of each 100-residue window in the two candidate sequences. PTS, proline/threonine/serine; CTCK, C-terminal cystine-knot domain. The schematics and profiles do not represent peptide coverage or measured glycosylation.

Figure 2. Proposed locations of seawater-detected mucin candidates at the Exaiptasia diaphana surface. KXJ08715.1 (magenta) is shown within mucus, consistent with its predicted signal peptide and absence of a predicted transmembrane domain. Two magenta molecules are joined to illustrate proposed polymerisation, without specifying a chemical linkage. KXJ09156.1 (amber) is shown at the apical membrane, reflecting its predicted C-terminal transmembrane segment. Localisation, glycosylation, polymerisation and protective roles remain hypothetical; seawater detection does not establish tissue origin or release mechanism. Protein shapes are schematic, not experimentally determined structures, and the illustration is not to scale. Illustration generated using OpenAI’s image-generation tool in ChatGPT (13 December 2026) from an author-directed description and revised following author feedback.

Figure 3. Proposed in situ sampling of the cnidarian secretome. (A) Mucin candidates and other extracellular proteins in seawater surrounding an anemone. (B) Collection of adjacent seawater without squeezing or scraping. (C) LC–MS/MS identification of candidate proteins for subsequent evaluation as indicators of animal condition. The natural-habitat scene depicts a proposed application; the present study used laboratory tubes. Sampling nearby water avoids the deliberate stimulation used to collect mucus in some proteomic studies (Ramírez-Carreto et al., 2019). Thermal stress can change coral mucus composition (Wright et al., 2019), motivating attention to animal condition and collection effects. Molecules are schematic and not to scale. Illustration generated using OpenAI’s image-generation tool in ChatGPT (https://chatgpt.com; 1 December 2026) from an author-supplied description and revised following author feedback.
