## Supplementary material for "Mucin candidates detected in seawater surrounding *Exaiptasia diaphana* (Cnidaria: Anthozoa)": Exaiptasia data: README.md

# Supplementary data

**Mucin candidates detected in seawater surrounding Exaiptasia diaphana (Cnidaria: Anthozoa)**

Josephine M. Oakley, John C. Bythell and J. Grant Burgess

Prepared 13 December 2026 for the revised manuscript.

## Contents

| Folder | Contents |
|---|---|
| `processed_data` | Six complete preliminary protein-identification tables and the complete thermal protein-intensity matrix (3,475 rows; 29 sample-profile columns plus six annotation/statistical fields). `source_index.tsv` identifies each source workbook and worksheet. |
| `sample_keys` | The six preliminary preparations, the 29 analysed thermal profiles, and the manuscript's full terminal-sampling schedule. |
| `results` | Candidate identification evidence; individual thermal intensities; six-group means and sample standard deviations; the HS2/C3 fold change; and supplied statistical results. |
| `sequence_sources` | Versioned NCBI FASTA and GenBank records for KXJ08715.1 and KXJ09156.1, Region annotations, PTS composition summaries, and all 3,141 complete 100-residue windows underlying Figure 1C. |
| `figures` | Copies of the three main-manuscript figures and their captions. These are main-figure assets, not additional experimental data or newly numbered supplementary figures. |
| `scripts` | Python scripts reproducing the protein summaries and sequence-composition tables from the included data. |

TSV files are UTF-8, tab-delimited text and can be opened in Excel, R or Python. They have one header row. Blank fields represent unavailable or inapplicable values, not numerical zeros. `not_listed` means the accession has no entry in that processed table; it does not establish biological absence.

## Experimental mapping

The sample keys use the experimental details in the revised manuscript's author-supplied Materials and methods. Original protein-data column headers and numerical values are retained unchanged. The keys are separate from the processed measurements.

The October 2019 preliminary experiment used one anemone, with surrounding-seawater collections at 5, 15, 30 and 60 min, a separate seawater negative control, and a whole-animal preparation after the final collection. `pilot_anemone_1` is a descriptive identifier used in this archive, not a recovered laboratory identifier. The body preparation's 60 min label identifies the final collection, not its processing time.

The February 2020 thermal dataset contains seawater profiles from two collections:

| Group | Collection | Temperature | Profiles |
|---|---|---:|---:|
| C3 | 4 February, 17:00; concurrent control | 26°C | 5 |
| HS2 | 4 February, 17:00; heat stress | 34°C | 5 |
| CS1 | 4 February, 17:00; cold stress | 4°C | 4 |
| C5 | 5 February, 10:00; concurrent control | 26°C | 5 |
| HS4 | 5 February, 10:00; heat recovery | 26°C | 5 |
| CS3 | 5 February, 10:00; cold recovery | 26°C | 5 |

The two analysed collections are 17 h apart. The 35°C HS3 collection belongs to the wider sampling schedule and is not among these 29 profiles. The terminal schedule describes 75 animals and 150 terminal preparations (75 seawater and 75 animal-body samples); those are collection totals, not the number of analysed thermal profiles. Replicate suffixes identify samples within a group and should not be treated as longitudinal animal identifiers across collections.

## Data and calculation conventions

- The preliminary tables preserve all source rows, including non-host and background entries. `Unused`, coverage fields and `Peptides(95%)` are the supplied identification outputs. Peptide counts are not protein concentrations, secretion rates or necessarily counts of unique peptide sequences.
- The thermal matrix preserves processed intensities and the facility's ANOVA and pairwise-result fields. Intensities are not absolute protein concentrations. Group means and sample SDs are calculated from the 29 supplied values for KXJ08715.1.
- The HS2/C3 fold change is calculated as `2 ** (mean_HS2 - mean_C3)`, giving 1.3105916089. The reported ANOVA q-value, 0.00387004, is the supplied six-group result, not a pairwise p-value. The scripts do not rerun identification, normalisation, ANOVA or pairwise testing.
- KXJ08715.1 is represented in all 29 thermal profiles. KXJ09156.1 is unlisted in the thermal matrix and is retained in the preliminary candidate-evidence table.
- PTS means proline, threonine and serine. Sequence coordinates are one-based and inclusive. Complete 100-residue windows advance by one residue; Figure 1C uses window midpoints. The tail summary uses the final 300 residues. These percentages describe amino-acid composition, not measured glycosylation or peptide coverage.

## Figure source information

The versioned protein records were retrieved on 13 December 2026 from NCBI:

- https://www.ncbi.nlm.nih.gov/protein/KXJ08715.1
- https://www.ncbi.nlm.nih.gov/protein/KXJ09156.1
- FASTA retrieval: https://eutils.ncbi.nlm.nih.gov/entrez/eutils/efetch.fcgi?db=protein&id=KXJ08715.1,KXJ09156.1&rettype=fasta&retmode=text
- GenBank retrieval: https://eutils.ncbi.nlm.nih.gov/entrez/eutils/efetch.fcgi?db=protein&id=KXJ08715.1,KXJ09156.1&rettype=gb&retmode=text

The GenBank Region table preserves location qualifiers in `GenBank_location`; the numerical start/end columns are for convenience. Signal-peptide and transmembrane features in Figure 1 are the manuscript's archived Phobius predictions. Their original output files are not included and the prediction analysis was not rerun when preparing this archive. The vertebrate comparisons are literature-based schematics, not sequence alignments or evidence of orthology.

Figure 2 illustrates the hypothesised locations of the two mucin candidates at the anemone surface and proposed polymerisation of KXJ08715.1. The connected magenta molecules are a conceptual association, not an established chemical linkage. Localisation, glycosylation, polymerisation and protective roles remain hypothetical; molecular shapes are schematic, not experimentally determined structures. Figure 3 is a conceptual illustration of a proposed future application, not a record of the tube experiment or a validated field-health test. Its image-generation attribution is retained in the caption. Figure files are the manuscript raster assets: Figure 1, 1,299 × 1,064 px; Figure 2, 1,774 × 887 px; Figure 3, 1,536 × 1,024 px. Separate production exports may be needed for a journal's image-resolution requirements.

## Reproduction

Python 3, using only the standard library:

```sh
python scripts/reproduce_protein_summaries.py
python scripts/reproduce_sequence_analysis.py
```

These commands recreate the result and sequence-summary TSV files from the included inputs. To reproduce Figure 1C, plot `PTS_percent` against `window_midpoint_aa`, separately for each accession in `sequence_sources/PTS_windows.tsv`.

## Scope and integrity

This archive contains processed identification/intensity data and reference-sequence data. It is not a raw mass-spectrometry deposit. Original workbook properties, personal file paths, printer settings and embedded notebook images are excluded. The original source workbooks have not been altered. Auxiliary workbook summary sheets are not reproduced; the full measurement tables, relevant supplied statistical fields and reproducible manuscript summaries are included instead.

`SHA256SUMS.txt` lists checksums for every other file in this archive. The archive does not grant a new licence to the study data. Public NCBI records retain their source provenance.
