## Supplementary material for "Mucin candidates detected in seawater surrounding *Exaiptasia diaphana* (Cnidaria: Anthozoa)": Exaiptasia data: reproduce_protein_summaries.py

```
#!/usr/bin/env python3
"""Reproduce candidate tables from the supplied processed TSV data.

Run from any directory: python scripts/reproduce_protein_summaries.py
Uses the Python standard library. Does not rerun the facility's identification,
normalisation, ANOVA or pairwise analysis; their fields are preserved as supplied.
"""
from pathlib import Path
import csv, math, statistics

ROOT = Path(__file__).resolve().parents[1]
def read(rel):
    with (ROOT / rel).open(encoding='utf-8', newline='') as f:
        return list(csv.DictReader(f, delimiter='\t'))
def write(name, fields, rows):
    p = ROOT / 'results' / name
    p.parent.mkdir(parents=True, exist_ok=True)
    with p.open('w', encoding='utf-8', newline='') as f:
        w=csv.writer(f, delimiter='\t', lineterminator='\n')
        w.writerow(fields); w.writerows(rows)

A, B = 'KXJ08715.1', 'KXJ09156.1'
pilot=[]
for sample in read('sample_keys/pilot_sample_key.tsv'):
    rows = read(sample['data_file'])
    for accession in (A,B):
        hits = [r for r in rows if r['Accession']==accession]
        assert len(hits)<=1
        h=hits[0] if hits else {}
        pilot.append([sample['sample_label'],sample['sample_material'],sample['collection_time_min'],accession,
                      'listed' if h else 'not_listed',h.get('Unused',''),h.get('Peptides(95%)',''),
                      h.get('%Cov(95)',''),sample['data_file']])
write('pilot_candidate_evidence.tsv',['sample_label','sample_material','collection_time_min','accession','listing_status',
      'Unused','Peptides(95%)','coverage_95_percent','source_file'],pilot)

matrix=read('processed_data/thermal_protein_intensities.tsv')
key=read('sample_keys/thermal_sample_key.tsv')
assert len(key)==29 and len(matrix)==3475
matches=[r for r in matrix if r['T: PG.ProteinAccessions']==A]
assert len(matches)==1
assert not any(B in r['T: PG.ProteinAccessions'].split(';') for r in matrix)
hit=matches[0]
groups={}; profiles=[]
for k in key:
    value=float(hit[k['matrix_column_header']])
    groups.setdefault(k['group_id'],[]).append(value)
    profiles.append([A,k['sample_id'],k['group_id'],value])
write('thermal_candidate_profiles.tsv',['accession','sample_id','group_id','processed_intensity'],profiles)
summary=[]
for group, vals in groups.items():
    k=next(k for k in key if k['group_id']==group)
    summary.append([A,group,k['treatment'],k['collection_date'],k['collection_time'],k['collection_temperature_C'],
                    len(vals),statistics.mean(vals),statistics.stdev(vals)])
write('thermal_group_summary.tsv',['accession','group_id','treatment','collection_date','collection_time',
      'collection_temperature_C','n_profiles','mean_processed_intensity','sample_SD'],summary)
diff=statistics.mean(groups['HS2'])-statistics.mean(groups['C3'])
write('thermal_HS2_vs_C3.tsv',['accession','comparison','difference_in_group_means','fold_change_2_to_difference'],
      [[A,'HS2 vs C3',diff,2**diff]])
write('thermal_supplied_statistics.tsv',['accession','ANOVA_significant_flag','ANOVA_minus_log_p_value',
      'ANOVA_q_value','significant_pairs_as_supplied'],[[A,hit['C: ANOVA Significant'],
      hit['N: -Log ANOVA p value'],hit['N: ANOVA q-value'],hit['T: Significant pairs']]])
write('thermal_candidate_listing.tsv',['accession','listing_status','n_profiles_with_reported_intensity'],
      [[A,'listed',29],[B,'not_listed','']])
assert {g:len(v) for g,v in groups.items()}=={'C3':5,'C5':5,'CS1':4,'CS3':5,'HS2':5,'HS4':5}
assert math.isclose(2**diff,1.3105916089233596,rel_tol=1e-12)
assert math.isclose(float(hit['N: ANOVA q-value']),0.00387004,rel_tol=1e-12)
print('Verified: 29 profiles; six groups; 1.3105916089-fold HS2/C3; supplied ANOVA q=0.00387004.')
```
