## Supplementary material for "Mucin candidates detected in seawater surrounding *Exaiptasia diaphana* (Cnidaria: Anthozoa)": Exaiptasia data: reproduce_sequence_analysis.py

```
#!/usr/bin/env python3
"""Reproduce sequence-composition tables from archived NCBI protein records.

Usage: python reproduce_sequence_analysis.py [directory]
The directory must contain candidates.fasta and candidates.gb; outputs are
PTS_summary.tsv, PTS_windows.tsv and GenBank_Regions.tsv in that directory.
Uses only the Python standard library. All residue coordinates are one-based
and inclusive. Unknown/ambiguous residues remain in sequence-length denominators
but are not counted as P, T or S. Full 100-residue windows advance by one residue.
"""
from pathlib import Path
import csv
import re
import sys

p = Path(sys.argv[1]) if len(sys.argv) > 1 else Path(__file__).resolve().parents[1] / 'sequence_sources'
records = {}
for block in (p / 'candidates.fasta').read_text().split('>')[1:]:
    header, *lines = block.splitlines()
    records[header.split()[0]] = ''.join(lines).strip().upper()
assert set(records) == {'KXJ08715.1', 'KXJ09156.1'}
summary, windows, regions = [], [], []
for accession, seq in records.items():
    counts = [sum(c in 'PTS' for c in seq[i:i+100]) for i in range(len(seq)-99)]
    for i, n in enumerate(counts):
        windows.append([accession, i+1, i+100, i+50.5, n, f'{n:.6f}'])
    whole = sum(c in 'PTS' for c in seq)
    tail = sum(c in 'PTS' for c in seq[-300:])
    summary.append([accession,len(seq),whole,f'{100*whole/len(seq):.6f}',len(seq)-299,len(seq),tail,f'{100*tail/300:.6f}',max(counts),len(counts)])
for record in (p / 'candidates.gb').read_text().split('//'):
    if not record.strip():
        continue
    accession = re.search(r'^VERSION\s+(\S+)',record,re.M).group(1)
    seq = re.sub('[^a-zA-Z]', '', record.split('ORIGIN',1)[1]).upper()
    assert seq == records[accession], f'FASTA and GenBank sequences differ: {accession}'
    for match in re.finditer(r'^     Region\s+([^\n]+)\n((?:                     .*\n)*)',record,re.M):
        location, qualifiers = match.groups()
        name = re.search(r'/region_name="([^"]+)"',qualifiers).group(1)
        note = re.search(r'/note="([^"]+)"',qualifiers)
        xref = re.search(r'/db_xref="([^"]+)"',qualifiers)
        positions = [int(x) for x in re.findall(r'\d+',location)]
        regions.append([accession,name,location.strip(),positions[0],positions[-1],xref.group(1) if xref else '', re.sub(r'\s+',' ', note.group(1)) if note else ''])
def write(name, header, rows):
    with (p / name).open('w',newline='') as f:
        w=csv.writer(f,delimiter='\t',lineterminator='\n');w.writerow(header);w.writerows(rows)
write('PTS_summary.tsv',['accession','sequence_length_aa','full_PTS_count','full_PTS_percent','tail_start_aa','tail_end_aa','tail_PTS_count','tail_PTS_percent','maximum_PTS_count_in_100aa_window','complete_window_count'],summary)
write('PTS_windows.tsv',['accession','window_start_aa','window_end_aa','window_midpoint_aa','PTS_count','PTS_percent'],windows)
write('GenBank_Regions.tsv',['accession','region_name','GenBank_location','start_aa','end_aa','database_cross_reference','annotation_note'],regions)
for row in summary:
    print('\t'.join(map(str,row)))
```
