## Supplementary figures and images for "Mucin candidates detected in seawater surrounding *Exaiptasia diaphana* (Cnidaria: Anthozoa)"

### Figure_1.png

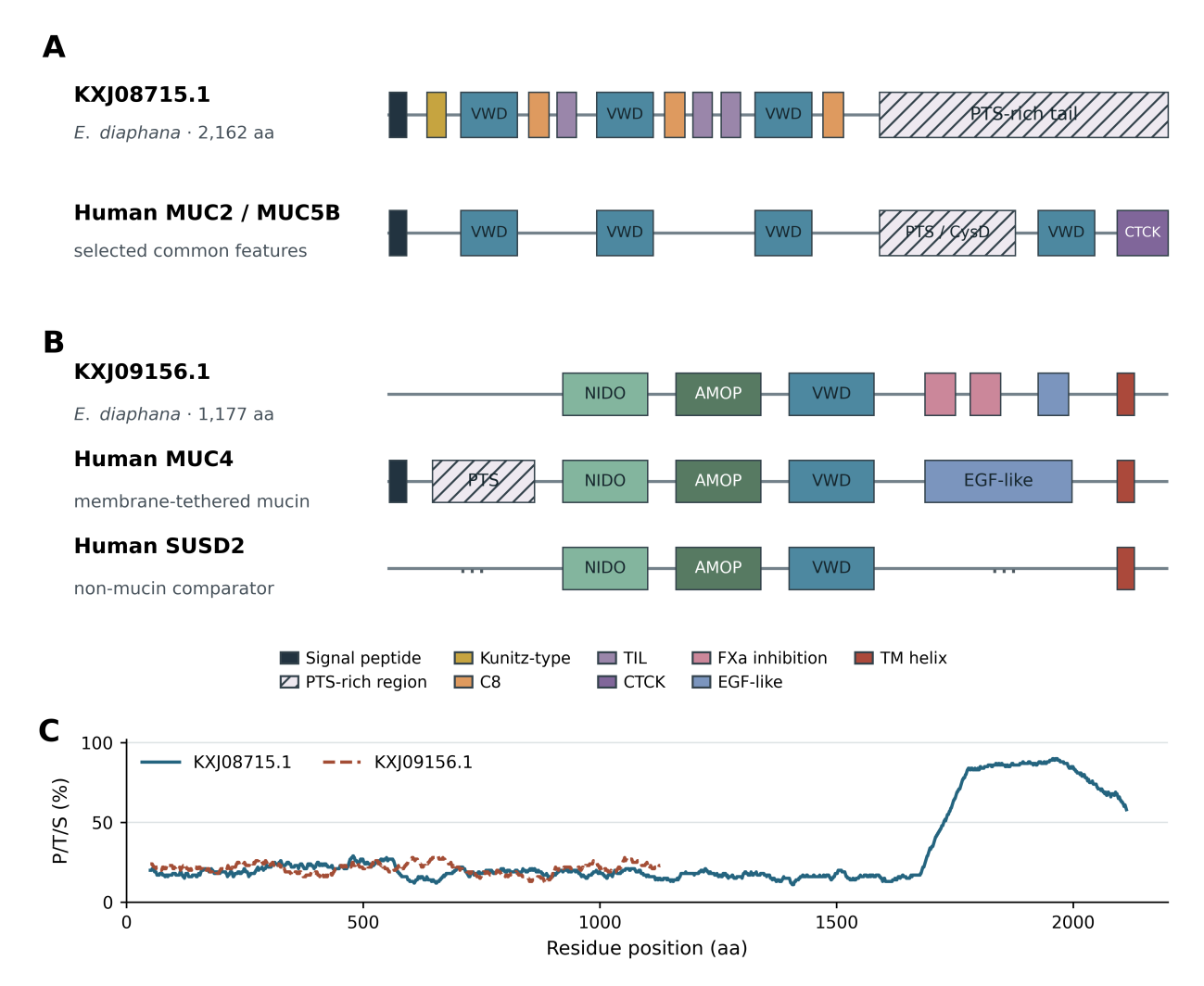

### Figure_2.png

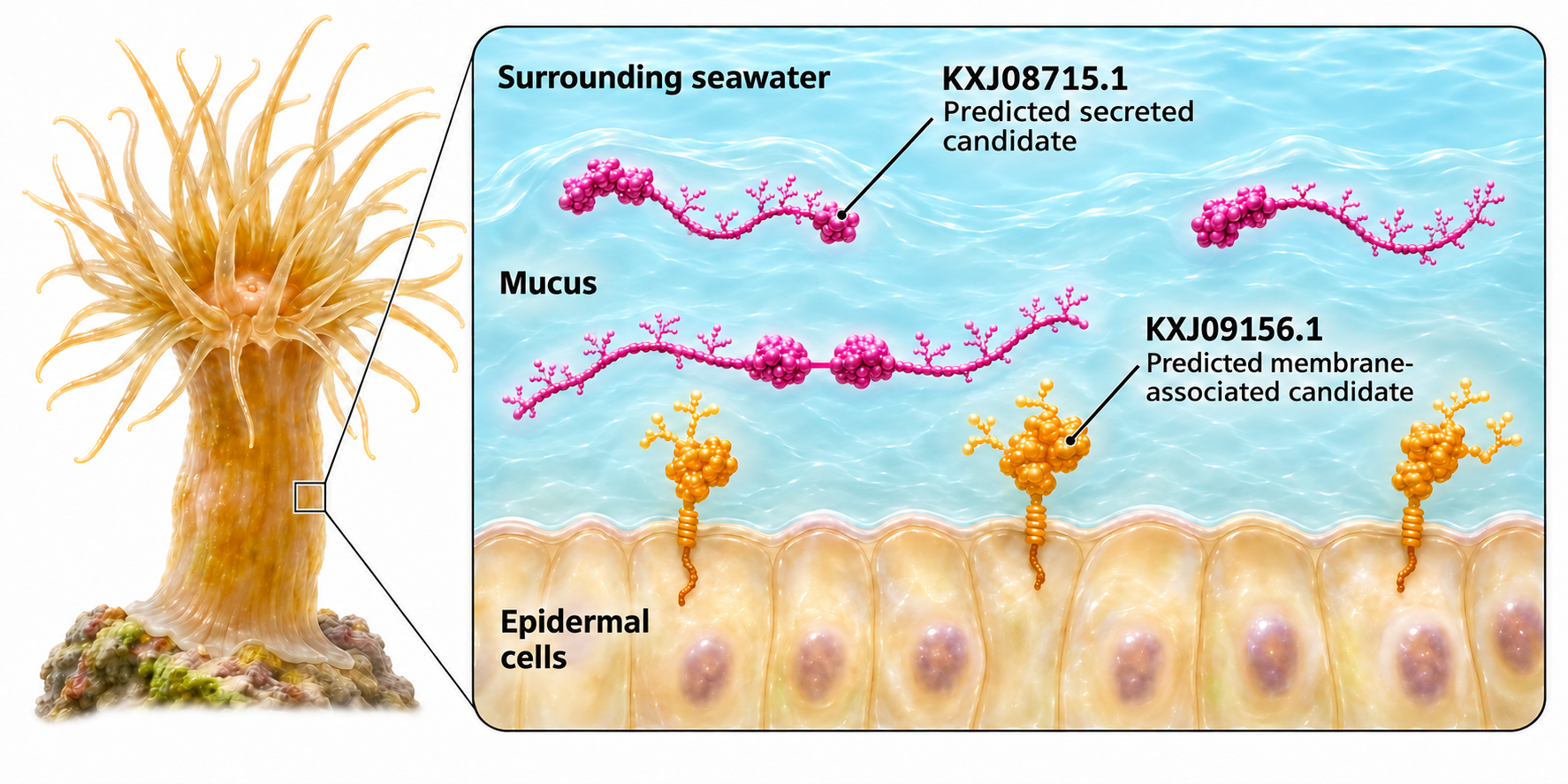

### Figure_3.jpeg

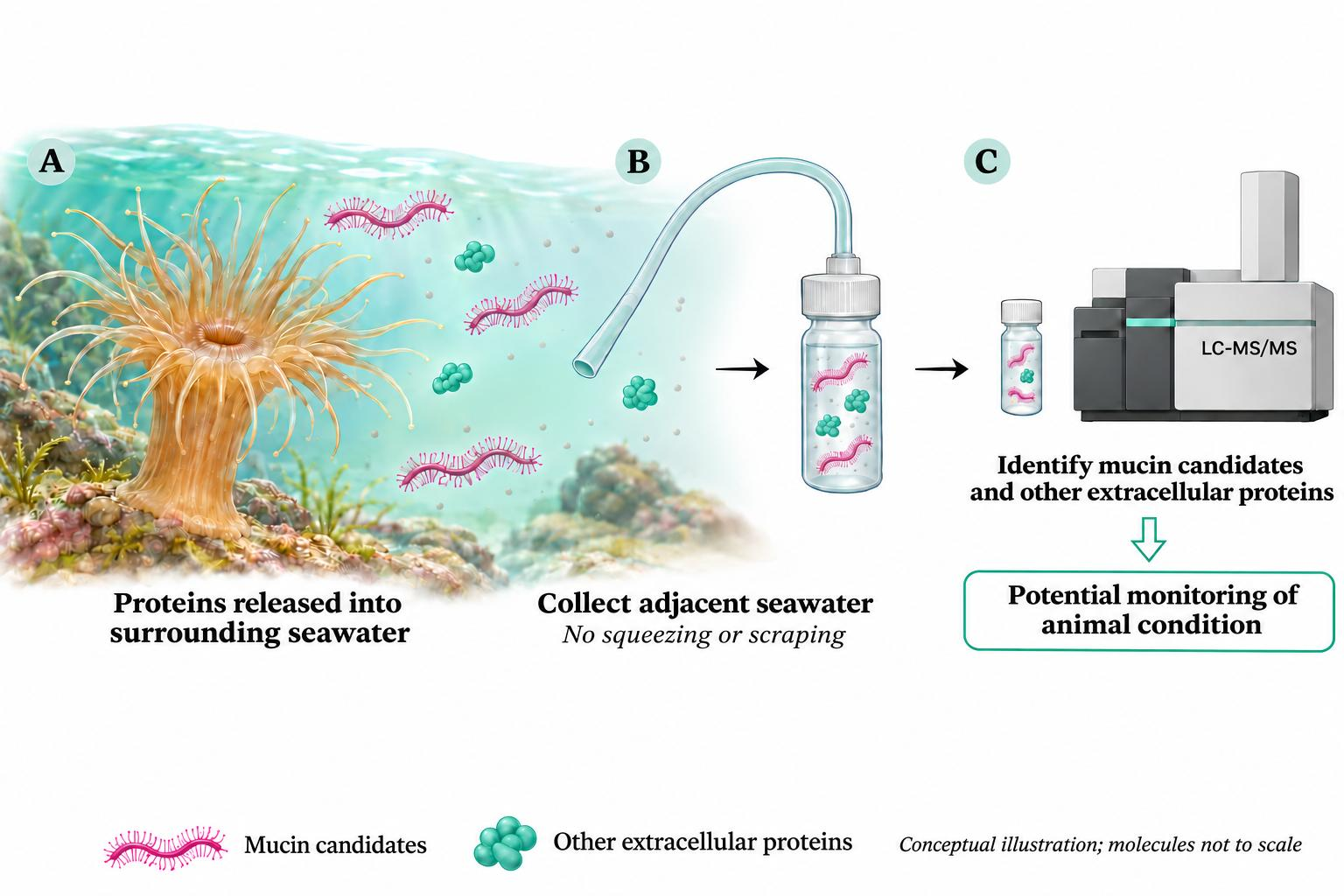
